# Quantifying Tree-Level Branch Turnover Rates Using Terrestrial LiDAR

**DOI:** 10.64898/2026.11.27.769744

**Authors:** Jack Dawson, Shilin Chen, Kim Calders, Yadvinder Malhi, Sruthi M. Krishna-Moorthy, Roberto Salguero-Gómez

## Abstract

1. Forests cover over 30% of land globally and play a critical role in the Earth’s carbon cycle. Forest carbon models depend upon accurate estimates of biomass production and turnover, yet branch turnover remains one of the least understood fluxes in global woodland ecosystems. Although terrestrial laser scanning (TLS) can now reconstruct individual trees in significant detail as quantitative structural models (QSMs), tracking the same structures between successive observations remains a major methodological challenge. This is primarily due to independently reconstructed QSMs differing in branch topology and order even where woody structure is unchanged. With the increased occurrence of TLS datasets, methods to extract valuable details from such data are becoming the limiting factor to its use.
2. We present an automated workflow for matching branches between bi-temporal QSMs of the same tree. It standardises the trunk by cutting both QSMs at the height where their trunks diverge, solves a global one-to-one assignment between candidate branches using a weighted cost and confidence score, and refines weaker matches against high-confidence anchor points. Unmatched first- to third-order branches are classified as lost or gained.
3. We applied the workflow to 687 trees in a 1.4 ha temperate broadleaf plot in Wytham Woods, UK, scanned leaf off in winter 2016 and 2022. In preliminary manual assessment of 100 branches from 20 trees, 81% were correctly classified as matched or lost. The mean tree-level branch turnover rate (BTR) was 8.44% yr*^−^*^1^. At plot level, branch loss was 10.6 Mg ha*^−^*^1^yr*^−^*^1^ (about 5% of standing branch biomass per year). Turnover declined strongly with tree size, while species and subplot effects were weak.
4. This study demonstrates that bi-temporal TLS can resolve within-crown branch loss and gain for individual trees non-destructively. Estimates depend on QSM reconstruction consistency and matching accuracy, however, and wider validation is needed before such rates inform forest carbon models. The code is openly available.

## Introduction

Forests are a major component of the terrestrial carbon cycle, and their climatic significance depends not only on how much carbon they store, but on how quickly that carbon moves through living and dead biomass pools. Live forest biomass contains a substantial fraction of all terrestrial carbon, yet the residence time of some of this carbon remains uncertain, particularly in structurally complex temperate forests under threat of land use change (Hansen et al., 2013). These uncertainties matter as forest carbon sinks are increasingly incorporated into climate mitigation strategies, even if their persistence under changing climate and land-use regimes remains difficult to predict (Pan et al., 2011; Drummond and Loveland, 2010). Accurately quantifying carbon turnover is therefore essential for determining whether forest biomass represents a durable sink or a more rapidly cycling pool than current models assume (De Kauwe et al., 2014). Although Terrestrial Laser Scanning (TLS) can now reconstruct individual tree architecture in considerable detail, reliably tracking the same structures between successive observations remains a major methodological challenge. Quantitative structural models (QSMs) generated independently from repeated scans may differ in branch position, topology and reconstruction, even where the underlying woody structure persists. Consequently distinguishing genuine within-crown structure changes from differences in model reconstruction remains difficult, limiting current applications of repeated TLS observations to whole tree assessments.

Forest carbon turnover emerges from processes operating at both stand and individual-tree scales, yet branch dynamics persist as a frequently overlooked component of this flux. Branch turnover remains poorly constrained, largely because branches are difficult to measure repeatedly, non-destructively and at the level of individual trees. Branch turnover includes both developmental branch shedding, as trees shed older, lower branches and produce new ones, and stochastic losses from damage caused by biotic or abiotic interactions (Muller-Landau et al., 2021). Previous estimates have often relied on transect-based litterfall collection, which captures branchfall as an aggregated flux but cannot attribute losses to individual trees or crown positions (Lim et al., 2024). Alternatively, small subsets of trees have been directly observed for their branch losses and gains, as shown by Lim et al. (2024) in their crown-ascent based model, the basis of which comes from the branch autonomy theory (Sprugel et al., 1991). One recent advancement is the crown-ascent approach which estimates branch turnover from observed changes in crown base position. However, this method has primarily been applied to pine trees whose regular whorls of branches and clearly defined main stems make crown ascent easier to interpret (Muukkonen and Lehtonen, 2004). In contrast to many conifers, temperate broadleaf trees often exhibit bifurcating architectures and co-dominant stems, making crown-base ascent a less repeatable proxy for branch turnover (Loyd et al., 2024).

The difficulty of measuring branch turnover reflects a broader limitation in forest carbon assessment: biomass is rarely observed directly, particularly at the level of individual organs or repeated structural change. Individual-level carbon dynamics are therefore often inferred from allometric models that estimate biomass from tree size (Piponiot et al., 2022). Allometry estimates biomass from stem dimensions (Bunce, 1968), whereas Terrestrial Laser Scanning (TLS) derived Quantitative Structural Models (QSMs) can reconstruct the three-dimensional woody architecture from which branch-level volume can be estimated (Calders, Verbeeck, et al., 2022). Near-range remote sensing now offers a way to reduce this dependence on indirect biomass estimation by measuring tree structure in three dimensions.

TLS estimates aboveground biomass reliably when compared with destructive measurements, particularly in broadleaved trees (Demol, Verbeeck, et al., 2022). By reconstructing tree architecture in three dimensions, TLS-derived QSMs move beyond stem-based allometry and allow woody volume to be estimated directly from structural shape. At Wytham Woods (UK), this approach revealed that a 1.4 ha plot contained 1.77 times more carbon than estimated using conventional allometric biomass models (Calders, Verbeeck, et al., 2022). In addition, results from a study done by Dong et al. (2026) demonstrate that, in accordance to destructive measurements, above ground biomass of branches is significantly more accurate using TLS than allometric equations. Yet the fine-scale structural information captured by TLS is often collapsed into plot-level estimates, leaving its potential for resolving individual tree dynamics underused (Picard et al., 2025). The limitation in understanding individual tree branch dynamics is particularly apparent in studies based on a single time point, where TLS can describe tree structure but cannot determine how that structure changes. The increasing availability of bi-temporal TLS data now makes it possible to move from static estimates of woody volume towards direct measurement of individual structural dynamics (Sorokina et al., 2026). In Wytham Woods, Chen et al. (Chen et al., 2026) demonstrated that changes in individual tree architecture can underpin apparent stability in plot-level aboveground biomass. Applying the dual time point approach to branch turnover requires a further methodological step, however. QSMs represent TLS point clouds as networks of fitted cylinders, allowing trunks and branches to be quantified as discrete structural components (Raumonen et al., 2013). To measure branch turnover through time, these structural components must be matched between successive models of the same tree. The remaining challenge is then fine-scale bi-temporal correspondence, where one must determine which branch in one QSM represents the same biological structure in a later QSM.

To overcome a lack of direct branch biomass measurements, we developed and applied an automated algorithm for matching QSM-derived branches of the same tree over time. The approach provides branch-level detail of within-crown structural dynamics, with a particular focus on branch turnover. With the expectation that branch dynamics play an important role in the maintenance and growth of the carbon pool within forests (Chen et al., 2026; Lim et al., 2024; Muller-Landau et al., 2021), we hypothesised that bi-temporal TLS data could resolve branch turnover at the individual-tree scale, and that variation in turnover would partly be explained by species identity and tree-level structural traits. The hypothesis would be falsified if bi-temporal TLS data failed to detect branch turnover, and if species identity and structural traits did not explain variation in turnover rates. To assess the efficacy of the branch matching algorithm, we used TLS point cloud data, and the resulting QSMs, from Wytham Woods for the winter of 2016 and 2022, where we quantified branch turnover across a 1.4 ha ForestGEO subplot, identified its principal drivers, and used the resulting estimates to predict branch turnover rates across the wider 18 ha plot.

## Materials and Methods

We developed a computational workflow to identify corresponding branches between QSMs reconstructed from repeated terrestrial laser scanning observations. The framework consists of trunk standardisation, candidate branch identification, confidence-weighted correspondence matching, and subsequent anchor-based refinement. We evaluated the method and demonstrated its application using bi-temporal TLS observations from Wytham Woods, UK. The following sections first describe the case-study dataset and its preparation, then introduce the matching algorithm and its validation, before outlining the ecological analyses used to demonstrate the method’s application.

### Study site

Wytham Woods is a temperate broadleaf deciduous forest that covers an area of 404 ha in Oxfordshire, UK. The woodland contains more than 20 tree species, five of which dominate the study area: Sycamore (*Acer pseudoplatanus*, ACERPS, *∼*53%), European Ash (*Fraxinus excelsior*, FRAXEX, *∼*28%), Common Hazel (*Corylus avellana*, CORYAV, *∼*9%), Common Hawthorn (*Crataegus monogyna*, CRATMO, *∼*7%), and English Oak (*Quercus robur*, QUERRO, *∼*2%)(Terryn et al., 2020). Management of the forest was abandoned during the twentieth century and therefore, due to regeneration, the main habitat type is a semi-natural ancient woodland (Butt et al., 2009). The specific study area within Wytham Woods from which data were collected is a 1.4 ha plot within the 18 ha plot monitored for use in the Forest Global Earth Observatory (ForestGEO)(*Wytham Woods* 2017). The 1.4 ha plot is arranged in a 100*×*140 metre rectangle and is located in the middle of the woodland. TLS data are periodically acquired within this region to monitor Wytham Woods forest dynamics (Chen et al., 2026). The availability of high-resolution, repeated, individually-segmented TLS observations, together with complex branching architectures characteristic of temperate broadleaf trees, makes this dataset a useful case study for evaluating branch correspondence under challenging structural conditions.

### Data collection

#### Field data acquisition

Forest inventory data were collected according to the standard Centre for Tropical Forest Science (CTFS) census protocol, which is designed to ensure comparability among ForestGEO forest plots (Butt et al., 2009). The plot at Wytham includes 18 one-hectare plots, each divided into 25 subplots of 20 *×* 20 m. All free-standing stems with a Diameter at Breast Height (DBH) *>*1 cm were assigned unique identifying tags. Where a stem is included as part of a group, or a multi-stem, and has a diameter *>*5 cm, each is tagged and assigned a ‘main’ or ‘secondary’ stem status. For this study, inventory data from August 2016 and June 2021 were used - the two closest census measurements to the TLS collection periods. DBH, species identity, and health status were recorded through visual assessment by field surveyors. A total of 709 trees, including 22 standing dead trees, were present in both 2016 and 2021 inventories.

#### TLS data acquisition

To complement the forest inventory dataset, TLS data were acquired under leaf-off conditions during the winter of 2016 (December 2015 and January 2016) and 2022 (February—March). Leaf-off acquisition reduces canopy occlusion relative to leaf-on scanning and improves visibility of wood structure, making such fine-scale details easier to observe. Scanning comprised of 48 scan locations arranged on a regular 20 m grid. Two scans were acquired at each location: one upright scan and one tilted scan, the latter improving coverage directly above the scanner and reducing canopy occlusion. Permanent hectare markers were used to reproduce scan locations as closely as possible between campaigns. The 2016 data were collected using a RIEGL VZ-400 terrestrial laser scanner and a RIEGL VZ-400i was used in 2022 (RIEGL Laser Measurement Systems GmbH, Austria). Both scanners operated using a pulse repetition rate of 300kHz and a narrow infrared laser beam of wavelength 1550 nm ensuring data-interoperability (Chen et al., 2026).

### TLS preprocessing and tree segmentation

TLS pre-processing and tree segmentation was done by Calders, Origo, et al. (2018). They imported the raw single-scan data into RiSCAN PRO software for noise filtering, scan co-registration and other preprocessing steps. The plot-level TLS data were downsampled to 2.6 cm resolution to reduce point density impacts on the extraction of structural parameters (Calders, Origo, et al., 2018). Each tree from 2016 was then quality controlled and segmented using the open-source software *Treeseg* (Burt et al., 2019). Tree segmentation for the 2022 data was manually performed by Liu et al. (2024) with the 2016 segmentation as a reference.

### Bi-temporal point cloud alignment

To obtain accurate overlap of TLS scans, consistent scanner placement is required to minimise error in co-registration, as the precision of alignment influences subsequent structural correspondence. Although both TLS campaigns followed comparable protocols, scanner locations were not identical between 2016 and 2022. As a result, point clouds of the same tree could exhibit spatial deviations between time points. Because branch matching requires positional consistency at the level of individual crowns, we used manually aligned tree-level point clouds produced by Chen et al. (2026). Alignment adjustments were made in the x, y, and z planes using open-source RStudio (Posit team, 2026), with visual inspection in CloudCompare (CloudCompare, 2025). Where trunks and major branches could not be fully aligned because of wind-induced displacement, growth, or reconstruction differences, manual alignment prioritised the co-registration of the trunk base (Chen et al., 2026).

### QSM reconstruction and optimisation

Woody volume and structural metrics can be determined from point clouds using QSMs. QSMs accurately estimate aboveground volume when compared to destructive harvesting methods (Calders, Newnham, et al., 2015; Demol, Calders, et al., 2021; Fan et al., 2020; Hackenberg et al., 2015; Raumonen et al., 2013; Vandendaele et al., 2024). The leaf-off conditions in which the TLS data were collected meant no leaf-removal processing was required before QSMs could be modelled using TreeQSM (Gonzalez de Tanago et al., 2018; Raumonen et al., 2013). By using a cover sets approach, TreeQSM reconstructs the trunk and branches by controlling the minimum and maximum patch diameters, which determines the refinement of the reconstruction (Chen et al., 2026). Cover patch sizes for the QSMs generated for Wytham Woods ranged from 0.02 m to 0.11 m, with an increment of 0.005 m (Chen et al., 2026).

TreeQSM v2.0 was used because validation against destructive harvest measurements indicated stronger agreement than alternative versions, and therefore greater accuracy in tree and branch volume estimation (Cooper, 2026, unpublished results). To optimise QSM generation, a protocol designed by Calders, Origo, et al. (2018) was followed, whereby the mean and standard deviation for ten QSMs generated for each cover patch value was calculated and the optimum determined. Once confirmed, the optimum patch size value was used to construct ten new QSMs, therefore reducing model uncertainty. Existing 2022 QSMs had been generated from closest-point aligned point clouds (Calders, Verbeeck, et al., 2022), which were not optimised for branch-level bi-temporal matching. Therefore, we refitted the 2022 QSMs using the manually aligned TLS dataset from Chen et al. (2026), as improved alignment was expected to increase the success of branch correspondence between years. The re-fitting process used the same optimum patch size value to construct a new QSM for each manually aligned tree. For each tree, all ten 2016 QSMs were compared with the 2022 QSM using the trunk-agreement procedure below, and the repeat whose trunk agreed to the greatest height was retained; the other repeats were not used further.

### Bi-temporal QSM matching

QSMs have largely been used to examine coarse whole-tree structural metrics and have yet to be consistently integrated for the understanding of branches (Chen et al., 2026). The stochasticity of QSM cylinder generation, alongside the slight variation in tree structure and point cloud uncertainty, makes bi-temporal QSM structure matching complex. To associate the QSM of an identical tree between two time points, we developed an automated method of branch-level matching.

#### Trunk standardisation

Branch matching assumes that the trunk provides a stable topological reference between time points. In TreeQSM v2.0, the trunk is defined as the central stem from which all branches originate. However, in broadleaf trees, frequent bifurcations and co-dominant stems can cause stochastic QSM fitting to assign different cylinders as the trunk in different model realisations or years. Such inconsistencies propagate through the branch hierarchy, altering branch order, dimensions, and lineage, thereby reducing the reliability of bi-temporal branch matching.

To reduce the error introduced by QSM fitting stochasticity, we developed a trunk-standardisation procedure. The aim was not to remodel the tree, but to identify the height at which the two trunks diverged and ensure that subsequent branches were assigned comparable branch orders between time points. Divergence was assessed using both the direction of trunk growth and the spatial separation between corresponding trunk points. The trunks from T1 and T2 were compared sequentially along their height. Both trunk centre-lines were resampled at the same absolute heights, evenly spaced from the higher of the two trunk bases to the lower of the two trunk tops, using as many points as the shorter trunk has cylinders. For each trunk position *i*, unit direction vectors were calculated as:

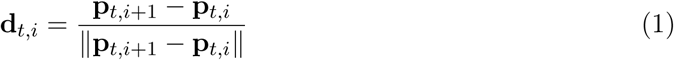

where **p***_t,i_* is the trunk centre co-ordinate for time point *t ∈* {1, 2} at position *i*. Directional disagreement *θ_i_* between the two trunks was then quantified as:

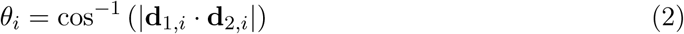

Trunk divergence was identified at the first position *k* where either the directional or spatial disagreement exceeded the predefined thresholds:

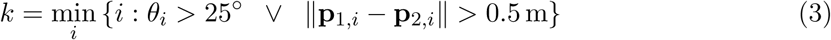

We chose these thresholds empirically after visual inspection of trunk-matching performance to distinguish genuine topological divergence from minor growth, sag, or registration differences. We performed the threshold refinement process iteratively, with trunk-matching quality being evaluated on ten randomly selected trees after each adjustment. The spatial threshold was applied only after the first-order branching region had been reached, so that small basal trunk registration differences were not incorrectly classified as trunk divergence. For complex trunks where this rule did not identify a stable divergence point, a fallback fork-detection check applied stronger angular thresholds of 60*^◦^*, which were confirmed by a subsequent angle exceeding 45*^◦^*. When divergence was detected, both trunks were cut at the divergence height, each at its nearest cylinder boundary. In each QSM, the trunk above the cut became a new first-order branch, and branches attached above the cut, together with all their descendants, increase in order by one. Trees with no divergence were not cut. This standardisation improved the consistency of the branch hierarchy before branch-level matching.

#### Phase One: Initial branch matching

TreeQSM provides branch-level structural descriptors, including base position, diameter, length, volume and lineage which together act as a positional and topological markers for bi-temporal matching. These descriptors are derived from TreeQSM’s ability to distinguish individual branches by assigning each an order value, defined as the number of bifurcations between the trunk and the branch. All branch orders are matched due to the inconsistency with which TreeQSM assigns orders, however only pairs containing at least one first-, second-, or third-order branch were retained for final biomass estimates, as these orders contribute the majority of branch biomass change. This approach is supported by Dong et al. (2026), who showed that branches above third order account for only *∼*1% of total above-ground biomass. Using these structural descriptors, the matching algorithm evaluated candidate branch pairs between T1 and T2 through a weighted cost (C) and confidence scoring framework (Fig. 1).

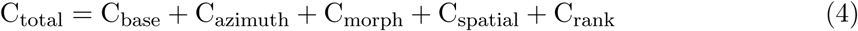

**Figure 1:**
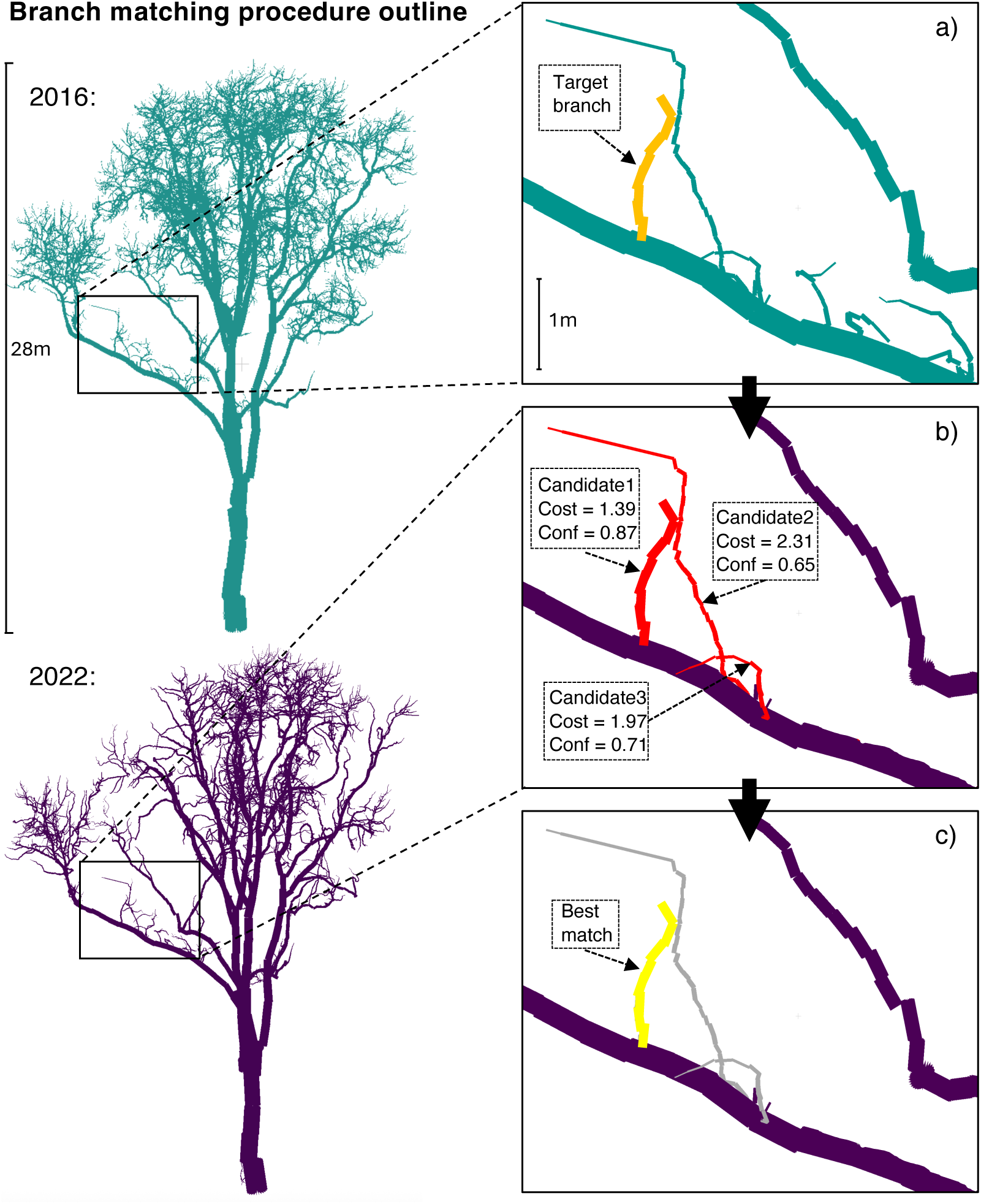
Branch matching procedure used to identify corresponding branches between repeat reconstructions. The same tree reconstructed in 2016 (cyan) and 2022 (purple) is shown on the left. Black boxes indicate the local search region within which the base of candidate branches must occur to be considered during matching. (a) A target branch from the 2016 reconstruction (orange) selected for matching. (b) Candidate branches from the 2022 reconstruction (red) identified within the search region, with associated matching cost and confidence scores shown for each candidate. Candidate 2 is below the 0.7 threshold for confidence and would be excluded before assignment. (c) Result of the global matching procedure, where the candidate was selected by the global assignment (yellow). Remaining candidate branches that were not selected are shown in grey.

The costs combined information on branch position, morphology, topology, and local spatial context. The contribution of each attribute is weighted according to both its importance for matching and its susceptibility to QSM fitting error. For instance, we assigned branch base position a greater weight than more variable descriptors such as branch length. We performed weight adjustments empirically, with branch-matching success being assessed on ten randomly selected trees after each alteration. For example,

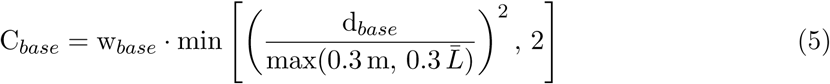

where d_base_ is the distance between the base points of the two branches,*L̄* is the mean length of the two branches, and w_base_= 3.0. In words, the distance between the two branch bases is compared with a tolerance that scales with branch size: 30% of the branches’ mean length, but never less than 0.3 m. Long branches can therefore be displaced further between scans (through growth, sag or reconstruction differences) before being penalised, while the 0.3 m floor stops the tolerance becoming unrealistically small for short branches. The ratio is squared, so small offsets add little cost while larger offsets are penalised increasingly strongly, and it is capped at 2 so that this single term cannot grow without limit.

Candidate matches were restricted to branches whose bases occurred within a cubic search region centred on the target branch base (Fig. 1). We empirically set the side length of this region to 15% of total tree height, allowing for growth, branch sag, and QSM uncertainty while excluding implausibly distant matches.

For each candidate pair, the weighted metrics combined into an overall matching cost, while a separate confidence score reflects a weighted average of per-term agreement.

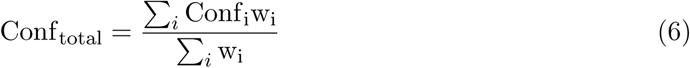

where w_i_ is the weight given to each metric.

All candidate pairs meeting the acceptance thresholds (confidence *≥* 0.7; cost *≤* 3.25, or *≤* 2.25 where the T1 branch is *<* 10 L) entered a single minimum-cost one to one assignment, so matches were chosen jointly rather than branch by branch (Fig. 1).

#### Phase Two: Anchor-based refinement

Phase two is an anchor-based refinement that incorporates triangulation. We treated branch pairs with a confidence *≥* 0.9 as high-certainty anchors, provided a minimum of four such matches were available. These anchors then defined a local spatial reference network against which branches that failed phase 1 could be reassessed. The triangulation metric was incorporated into the matching cost function as an additional term.

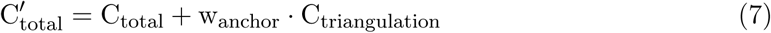

where C_triangulation_ assessed the preservation of relative spatial relationships between candidate branches and nearby anchor matches across time points. We then repeated the matching process using the revised cost function where w_anchor_ = 2.5.

#### Phase Three: Parent-level triangulation

Phase three further refines distal branch matches affected by the branch curvature and sag. In the outer crown regions, global triangulation could become distorted because the distal ends of long branches often deviate substantially between time points. To reduce this effect, triangulation was recalculated using anchor branches that shared the same parent branch, thereby introducing a more localised structural reference frame. Branches that were successfully matched during this stage updated the previous matching results. Remaining unmatched branches from T1 were classified as lost, while unmatched branches from T2 were classified as gained. All weighting coefficients and threshold values were selected empirically through iterative testing and visual assessment of matching performance.

#### Classification of lost and gained branch biomass

The biomass and carbon were subsequently calculated by multiplying the QSM-derived volume of each branch with the associated wood density and carbon coefficient values for that specific species. Such values were obtained from Chave et al. (2009), and Butt et al. (2009) and Fenn et al. (2015), respectively. Although the matching algorithm identified both gained and lost branches, the primary turnover metric was defined using annualised biomass loss relative to initial standing branch biomass. This definition was chosen because lost branches represent the direct transfer of woody biomass out of the living standing pool.

The branch matching algorithm was implemented in Python (Python Software Foundation, 2026). Development and refinement of the algorithm scripts were supported by Claude Opus 5.5 (accessed November 2026). All AI-generated code was reviewed, tested and revised by the authors, who confirmed accuracy and reproducibility of results.

#### Branch matching algorithm accuracy analyses

To evaluate the reliability of branch classifications produced by the matching algorithm, a subsample-based validation procedure was conducted. Twenty trees were randomly selected from the 687 individuals with estimated branch turnover rates. For each selected tree, five branches were randomly chosen for manual assessment. Branch classifications were visually evaluated in CloudCompare (CloudCompare, 2025) by comparing the spatial correspondence and topology of branches between time points. Each branch was assessed as either correctly classified (score = 1) or incorrectly classified (score = 0) according to whether the assigned status (matched or lost) agreed with manual interpretation. Overall classification accuracy was calculated as:

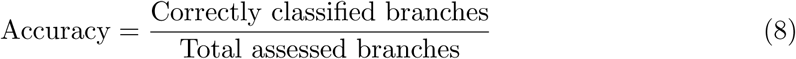

Random subsampling was used to minimise selection bias and provide a preliminary estimate of algorithm performance across the dataset.

### Statistical analyses

Although the matching algorithm identified both gained and lost branches, we calculated branch turnover rate (BTR) as the annualised proportion of standing branch biomass at the first time point that was lost between observations. BTR therefore represents a continuous proportional response bounded between 0 and 1, later turned into percentages for interpretation.

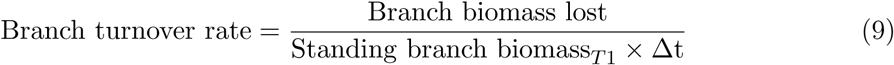

Despite no individuals in this dataset having a branch turnover rate of 0 or 1 — which would suggest none or all branches from the first time point would be lost — BTR values were transformed to be bounded between 0.001 and 0.999 to avoid boundary effects. It must be made clear, however, that this measure of branch turnover rate is an estimate that contains caveats. Reconstruction noise that leaves branches unmatched inflates the amount of loss, while incorrect matches hide real loss. Branches over third order, which turnover fastest, are excluded due to their lack strong influence on above ground biomass (Dong et al., 2026). Branches that grew and were lost between scans are unobserved and partial breakage of a matched branch is not counted. Where the two years’ upper trunks differ above the trunk cut, they can be counted as one lost and one gained branch, which can be a large volume.

To investigate the ecological drivers of BTR, we used hierarchical Bayesian models — an appropriate framework due to the grouping within species and spatial locations, with substantial variation in sample sizes among groups. By using partial pooling it allowed species- and location-level estimates to share information across the wider dataset, reducing instability in poorly represented groups while retaining group-level variation (Cressie et al., 2009; Martínez Cano et al., 2019).

As BTR was modelled as a continuous proportional response, we used Bayesian beta regression with a logit link for the conditional mean response. Candidate models were constructed to assess the effects of tree size, stand structure, species identity, and spatial location on branch turnover. We log-transformed DBH prior to analysis to reduce skewness and improve linearity between tree size and branch turnover rate. All models used weakly informative priors and were fitted using four Markov Chain Monte Carlo (MCMC) chains of 4000 iterations, including 2000 warm-up iterations per chain. We refit the models with increased *adapt_delta* and *max_treedepth* values as it was necessary to resolve divergent transitions.

We assessed model convergence using R-hat statistics and visual inspection of trace plots, and further evaluated model fit using posterior predictive checks and residual diagnostics. Candidate models were compared using approximate leave-one-out cross-validation (LOO-CV) (Vehtari et al., 2017). We used differences in expected log predictive density (ELPD) to assess relative predictive performance and potential over-fitting. All analyses were conducted in R v4.2.1 using the package *brms* (Bürkner, 2017), which interfaces with *Stan* for Bayesian inference (Carpenter et al., 2017).

To evaluate whether branch turnover rate was associated with tree size, stand structure, species identity, and spatial location, we fitted a series of hierarchical beta regression models. We constructed the candidate models to represent increasing ecological and statistical complexity. Species identity and spatial location were included as hierarchical grouping factors because both may influence branch turnover through differences in architecture, competition, and local stand conditions. Treating these effects hierarchically also reduced instability caused by uneven sample sizes between species. The list of candidate models can be found in Table S2.

## Results

### Bi-temporal branch matching results

The branch matching algorithm measured branch loss from two time-points, allowing absolute branch biomass loss to be calculated. Fig. 2 shows an example where the matching algorithm successfully highlighted multiple branches that had fallen between 2016 and 2022. We conducted a preliminary classification accuracy assessment using a random subsample of 20 trees, with five branches manually assessed per tree using visual inspection in CloudCompare. Overall classification accuracy was *∼*81%, indicating that the algorithm was generally successful in identifying matched and lost branches across the dataset. Matching performance declined primarily in distal crown regions and subsequent to co-dominant stem bifurcations, where the branch sag and stochastic variation in QSM reconstruction reduced topological consistency between time points.

**Figure 2:**
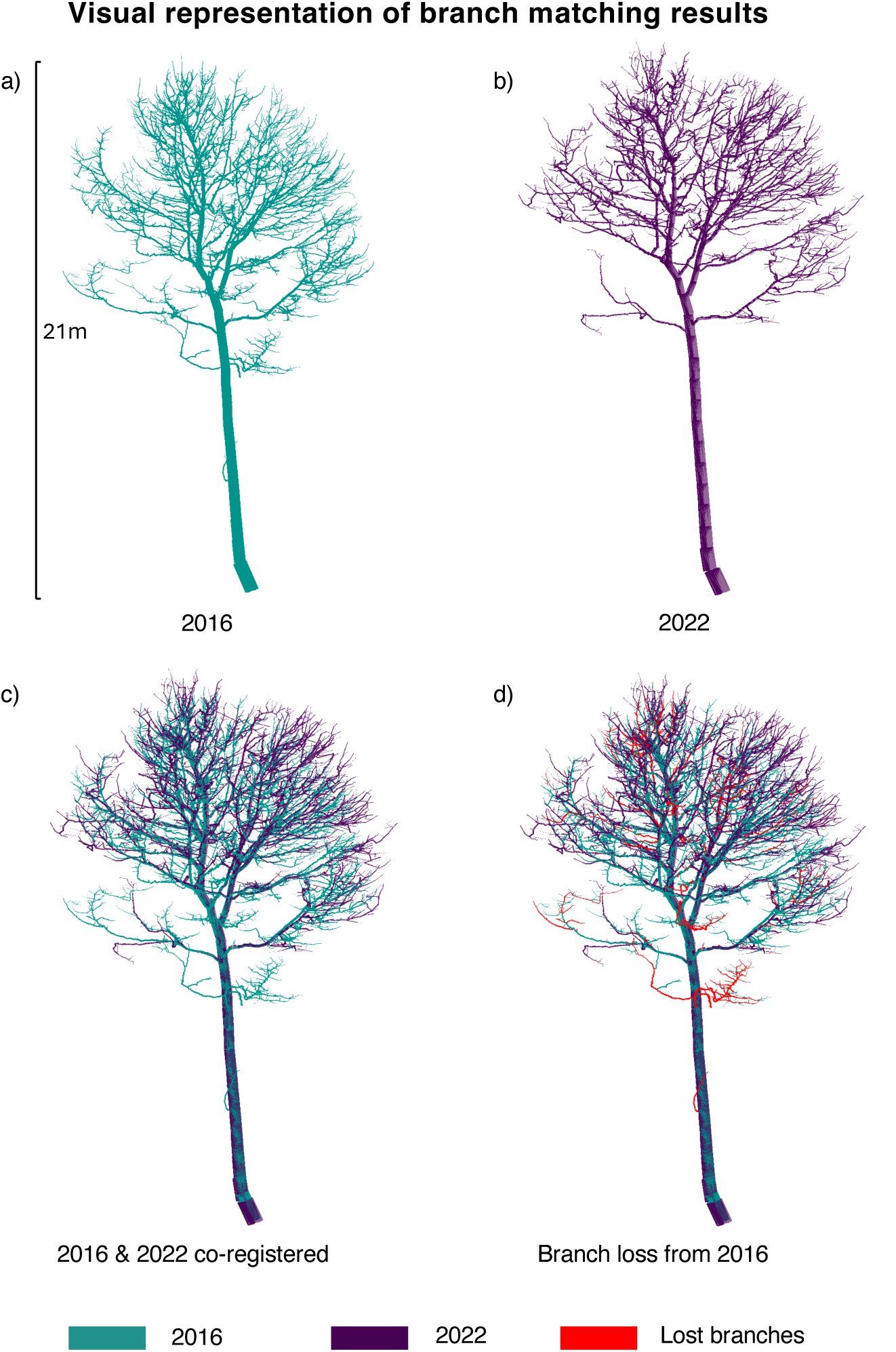
Temporal comparison of tree structure between 2016 and 2022 using co-registered terrestrial laser scanning QSM reconstructions of the same tree. (a) QSM tree structure in 2016 (cyan). (b) QSM tree structure in 2022 (purple). (c) Co-registration of the 2016 and 2022 QSM reconstructions. (d) Detected branch loss between 2016 and 2022, with branches classified as lost by the branch-matching algorithm highlighted in red.

### Branch turnover rate results

The mean tree-level branch turnover rate for the 1.4 ha plot was 8.44 *±* 3.60% yr*^−^*^1^ (mean *±* 1 sd). The plot level rate was 5.0 % yr*^−^*^1^. This estimate includes 687 trees comprised of the five main species found in Wytham Woods (Table 1). The remaining 22 trees were excluded from the branch turnover measurements due to being classed as dead (n = 22). The mean branch turnover rate for each species varied with a range of 11.3% to 4.39% yr*^−^*^1^. The distribution of branch turnover rates does not appear to demonstrate a location-influenced pattern through the plot, as can be seen in Fig. 3. Branch turnover rates were higher among smaller individuals — a pattern that was consistent with subsequent model results.

**Figure 3:**
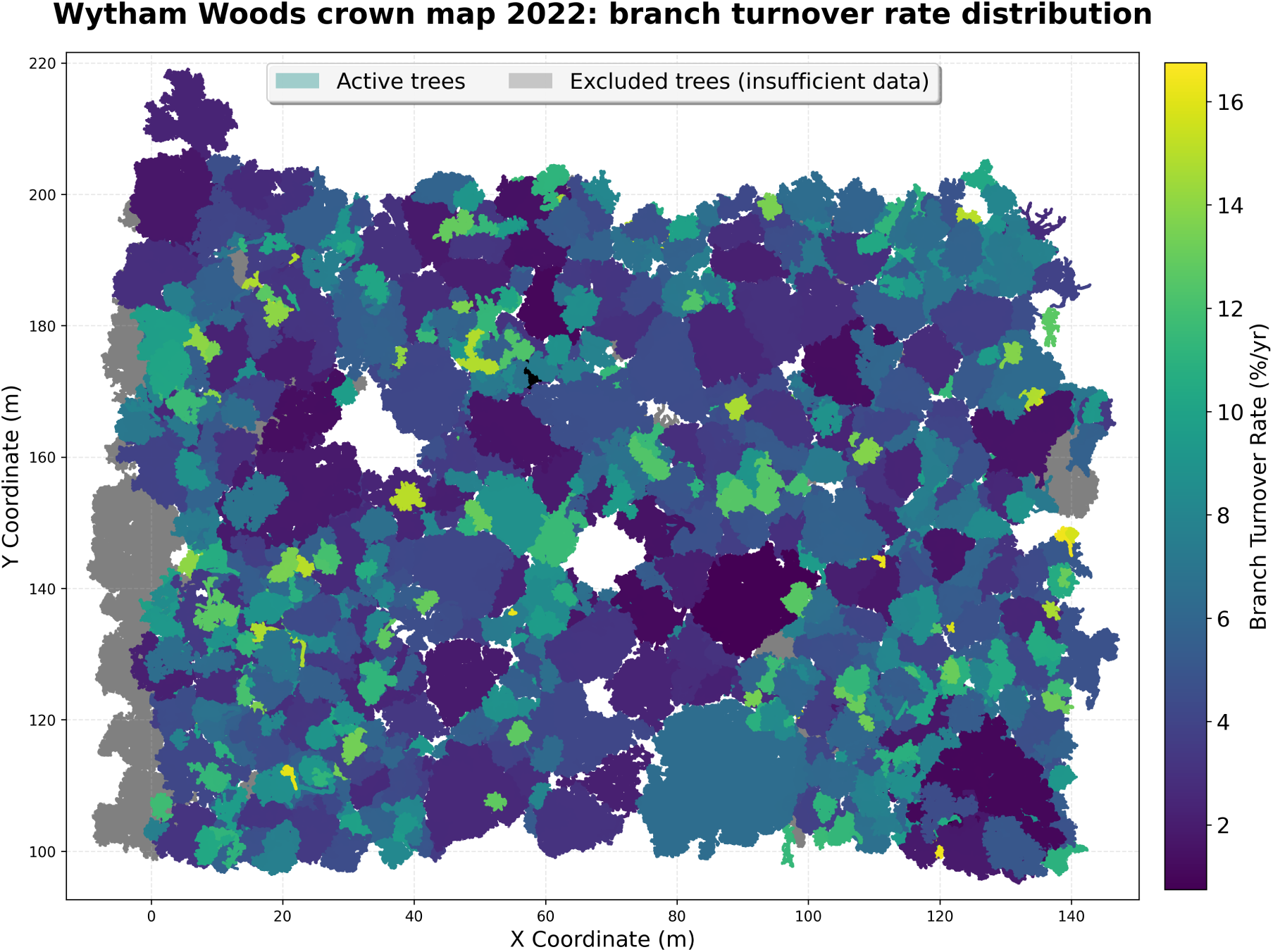
Crown map of the 1.4 ha Wytham Woods subplot nested within the 18 ha ForestGEO plot, showing spatial variation in branch turnover rate among individual tree crowns. Colours represent calculated branch turnover rate (%/yr), while grey crowns denote trees excluded from analysis owing to insufficient data availability (issues in QSM reconstruction, lack of census data or tree death between the two TLS data collection periods)

**Table 1:** Plot- and branch-level biomass dynamics for the dominant tree species within the 1.4 ha Wytham Woods subplot. Values are reported for *Acer pseudoplatanus* (ACERPS), *Quercus robur* (QUERRO), *Fraxinus excelsior* (FRAXEX), *Corylus avellana* (CORYAV), and *Crataegus monogyna* (CRATMO), together with totals across all species. The table summarizes species abundance (number of trees), 2016 (T1) and 2022 (T2) biomass stocks, absolute changes between sampling periods, total and annual branch biomass loss, and estimated annualized branch biomass gains, losses, and net changes. Stocks and absolute changes are expressed in megagrams (Mg), annual branch loss in Mg yr*^−^*^1^, and area- and time-standardized rates in Mg ha*^−^*^1^ yr*^−^*^1^. The gain:loss ratio is annual branch biomass gain divided by annual branch biomass loss, and totals for this row are calculated from the summed gains and losses. Corresponding carbon values are provided in the Supplementary Materials.

| **Scale** | **Metric** | **Measurement** |  |  |  |  | **Totals** | **Unit** |
|---|---|---|---|---|---|---|---|---|
| **Plot** | Species | ACERPS | QUERRO | FRAXEX | CORYAV | CRATMO |  |  |
|  | No. trees | 512 | 34 | 75 | 43 | 23 | 687 |  |
|  | T1 Biomass | 337 | 120 | 71.6 | 3.09 | 2.09 | 533 | Mg |
|  | T2 Biomass | 332 | 119 | 80.3 | 3.24 | 1.94 | 537 |  |
|  | Biomass Change | -4.26 | -0.809 | 8.72 | 0.144 | -0.140 | 3.65 |  |
|  | Net biomass change (annual, per ha) | -0.507 | -0.0963 | 1.04 | 0.0171 | -0.0167 | 0.435 | Mg ha<sup>−1</sup>yr<sup>−1</sup> |
| **Branch** | T1 Biomass | 189 | 64.9 | 40.3 | 2.45 | 1.53 | 298 | Mg |
|  | T2 Biomass | 181 | 65.3 | 44.1 | 2.59 | 1.43 | 295 |  |
|  | Biomass Change | -7.55 | 0.415 | 3.80 | 0.133 | -0.0952 | -3.29 |  |
|  | Biomass loss | 58.5 | 15.3 | 12.6 | 1.45 | 1.03 | 88.9 |  |
|  | Biomass loss (annual) | 9.74 | 2.56 | 2.11 | 0.242 | 0.172 | 14.8 | Mg yr<sup>−1</sup> |
|  | Net biomass change (annual, per ha) | -0.899 | 0.0494 | 0.453 | 0.0158 | -0.0113 | -0.392 | Mg ha<sup>−1</sup>yr<sup>−1</sup> |
|  | Biomass loss (annual, per ha) | 6.96 | 1.83 | 1.51 | 0.173 | 0.123 | 10.6 |  |
|  | Biomass gain (annual, per ha) | 6.06 | 1.87 | 1.96 | 0.189 | 0.112 | 10.2 |  |
|  | Gain:loss ratio | 0.871 | 1.03 | 1.30 | 1.09 | 0.908 | 0.963 | – |

The branch loss in the examined 1.4 ha plot in Wytham Woods between 2016 and 2022 was estimated at 10.6 Mg ha*^−^*^1^yr*^−^*^1^ (5.01 Mg C ha*^−^*^1^yr*^−^*^1^) and branch gain, which was inferred as branch loss plus the net change in standing branch biomass, was 10.2 Mg ha*^−^*^1^yr*^−^*^1^ (4.84 Mg C ha*^−^*^1^yr*^−^*^1^) giving a net loss of 0.39 Mg ha*^−^*^1^yr*^−^*^1^ (0.17 Mg C ha*^−^*^1^yr*^−^*^1^). Over the interval, 29.8% of T1 branch biomass was lost and these per hectare values include only analysed trees and are therefore lower bounds for the plot.

### Branch turnover rate model results

Model comparison indicated that candidate models had similar predictive performance, as differences in ELPD were small relative to their standard errors. Watanabe-Akaike Information Criterion (WAIC) values also showed minimal differences among models. There was therefore limited statistical support for selecting a more complex model on predictive performance alone. Model selection was therefore guided by the inferential aims of the study in addition to parsimony. We retained the random intercept model (equation 10) as the primary model because it provided comparable predictive performance while accounting for both species- and location-level variation.

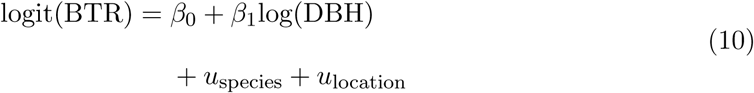

The final model described branch turnover rate (BTR) as a function of log-transformed DBH, with species and location included as hierarchical random intercepts. The fixed effect of log-transformed DBH was strongly negative, and its 95% credible interval did not overlap zero (*β* = -0.48, 95% CrI = -0.52 to -0.45). This indicates that branch turnover declined consistently with increasing tree size. As DBH was log-transformed, the relationship reflects proportional rather than absolute increases in stem diameter. The negative slope therefore suggests that turnover declines rapidly among smaller trees before gradually levelling off at larger sizes. Although the model is linear at the logit scale (equation 11), transformation to the probability scale produced a non-linear decline in predicted branch turnover with increasing DBH (equation 12).

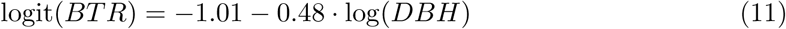

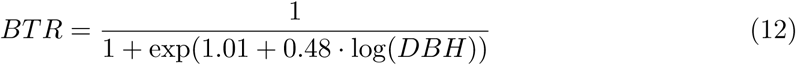

Species identity showed moderate variation in baseline turnover rates (sd = 0.15), whereas variation among locations was comparatively small (sd = 0.07). Global effects were well estimated with narrow credible intervals and convergence diagnostics were generally satisfactory (*R̂* = 1). Model predictions indicated that a tree with a DBH of 10 cm had an expected branch turnover rate of approximately 10.7% yr*^−^*^1^, compared with 5.3% yr*^−^*^1^ for a 50 cm tree and 3.8% yr*^−^*^1^ for a 100 cm tree (Fig. 4). These predictions demonstrate that smaller trees experienced substantially higher branch turnover than larger individuals. However, some uncertainty remained in the group-level variance estimates, particularly for species effects (Fig. S5).

**Figure 4:**
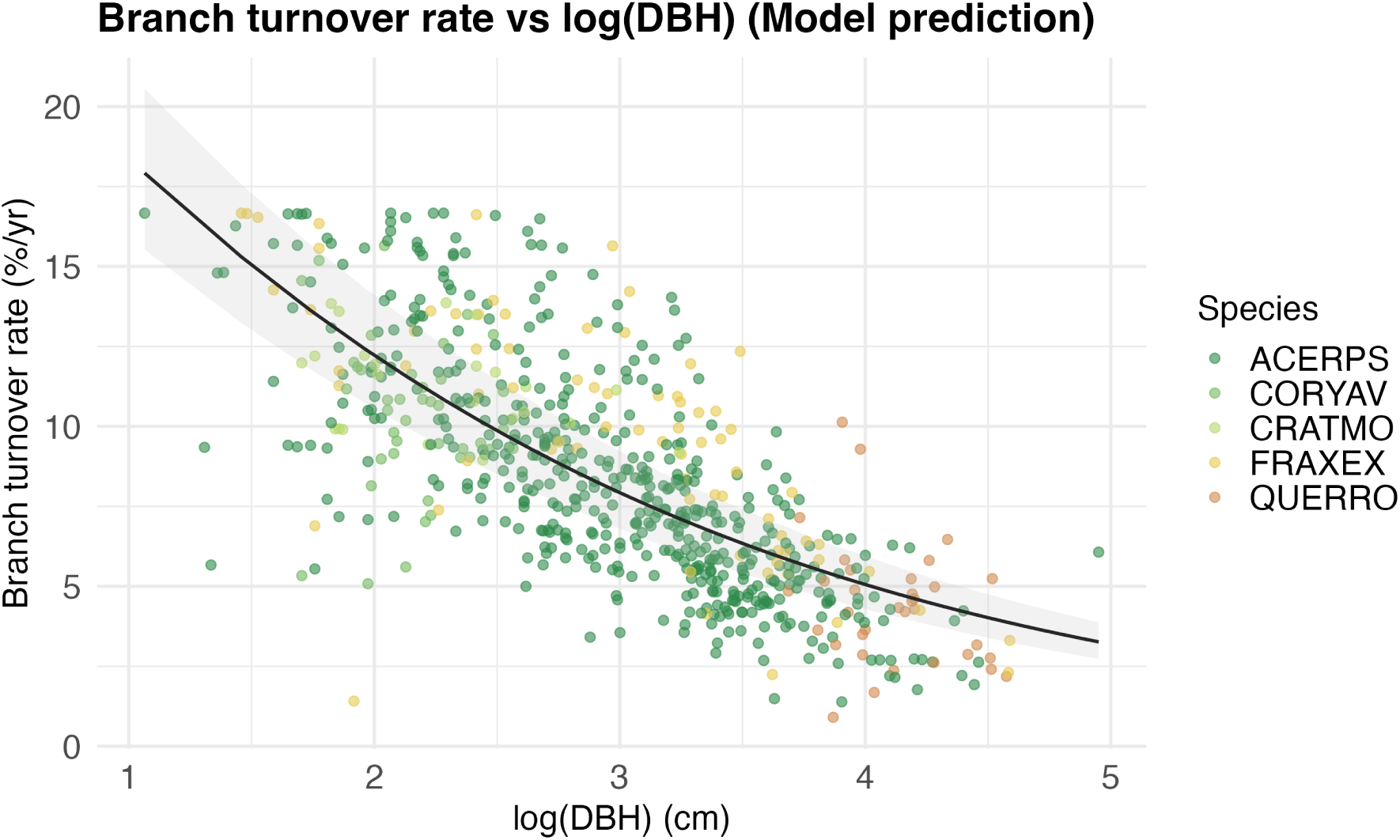
Relationship between branch turnover rate and log(DBH) across all sampled trees from the Wytham Woods 1.4 ha plot. Points represent individual trees coloured by species, while the black curve shows the fitted model prediction with 95% credible intervals.

### Scaling branch turnover rate to the whole ForestGEO plot

The 18 ha plot differed from the 1.4 ha plot in both species composition and DBH distribution, containing a higher proportion of Ash, a lower proportion of Sycamore, and substantially more small individuals (Fig. S1). The 2016 census of the 18ha plot contained a total of 19,592 individual trees, of which 17,748 had a 2016 DBH and were included in the prediction dataset. Sycamore (54%) and Ash (28%) comprised the majority of individuals. Applying the fitted model to the full 18 ha inventory allowed estimation of branch turnover across the 18 ha ForestGEO plot. Predictions were population-level so each tree’s predicted BTR depends on its DBH alone. In the 18ha plot, predicted branch turnover rate averaged *∼*10.5% yr*^−^*^1^. The distribution of branch turnover rate, basal area and mean DBH across the 18 ha plot are shown in Fig. 5.

**Figure 5:**
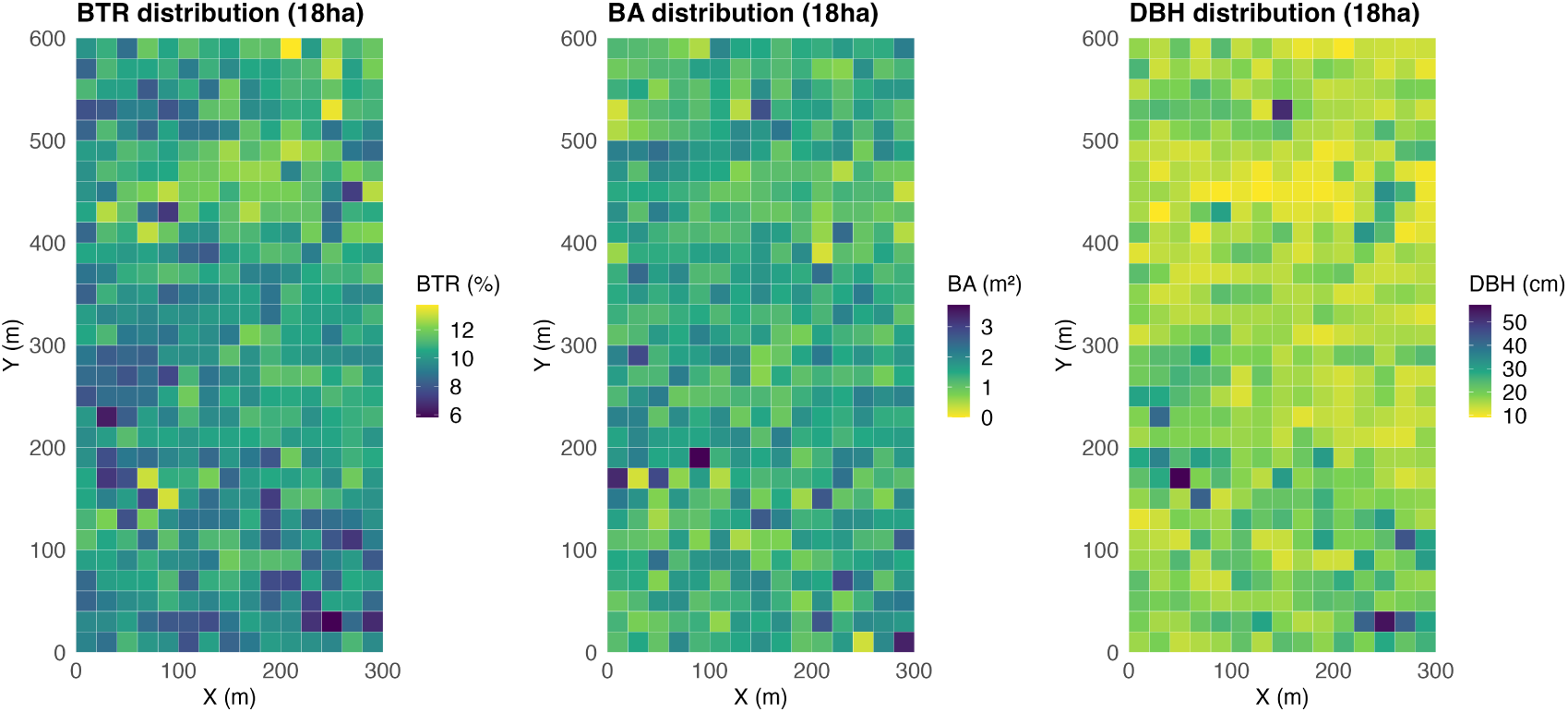
Spatial distribution of mean branch turnover rate (BTR), basal area (BA), and diameter at breast height (DBH) across the 18 ha Wytham Woods ForestGEO plot (600 *×* 300 m). Each cell represents a subplot within the plot grid. In the left panel, brighter colours indicate higher mean branch turnover rates (%/yr) and darker colours indicate lower turnover rates. In the central panel, darker colours indicate higher mean basal area (BA) (m^2^), while brighter colours indicate lower basal area. In the right panel, darker colours indicate higher mean DBH (cm) and brighter colours indicate lower mean DBH values.

Predicted tree-level branch turnover rate declined strongly with increasing tree size and had a weak negative correlation with basal area across the 18 ha plot (Fig. 6). The decline with size is built into the model due to DBH being the only predictor. Credible intervals widened slightly at extreme DBH values, reflecting greater uncertainty for very small and very large individuals.

**Figure 6:**
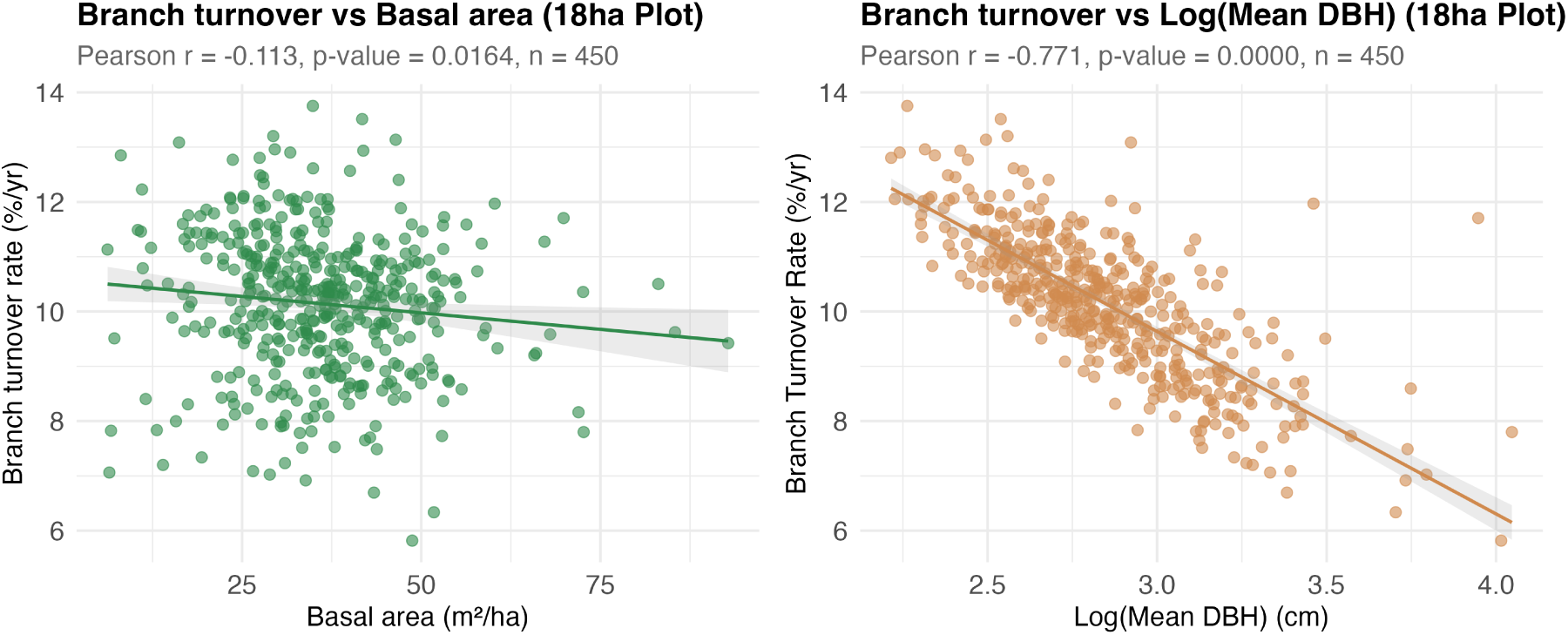
Relationships between branch turnover rate and stand structural variables across the 18 ha Wytham Woods ForestGEO plot. The left panel shows the relationship between branch turnover rate and basal area (m^2^/ha), demonstrating a weak negative correlation. The right panel shows the relationship between branch turnover rate and log(Mean DBH) (cm), demonstrating a strong negative correlation. Solid lines represent fitted linear relationships, with shaded regions indicating 95% confidence intervals.

## Discussion

Covering over a third of Earth’s land, forests play a critical role in the global carbon cycle. Aboveground woody productivity and aboveground woody residence time contribute significantly to the variation in aboveground biomass in mature forests (Muller-Landau et al., 2021). Existing carbon cycle frameworks for global forests quantify major ecosystem fluxes including litter-fall, soil respiration, and woody biomass accumulation (Fenn et al., 2015). Yet, branch turnover remains poorly resolved despite representing a direct transfer of carbon from living woody biomass into deadwood and detritus. This study demonstrates that branch turnover is a substantial woody carbon flux, reaching an average predicted tree-level value of *∼*10.5% yr*^−^*^1^ for the 18 ha Wytham Woods plot. These results suggest that branch biomass cycles on decadal timescales, highlighting a dynamic component of forest carbon cycling that is currently under-represented in many models. Potential misallocation of branch biomass to longer-lived stem biomass could therefore lead to systematic overestimation of long-term carbon residence times within forests (Lim et al., 2024). These oversights persist in a large majority of forest carbon models, even in extensively studied forests like Wytham Woods. The directly measured plot-level branch turnover rate of the 1.4 ha plot (5.0% yr*^−^*^1^) can be extrapolated to show that the whole standing branch biomass pool of the 1.4 ha plot in Wytham Woods could be recycled every *∼*20 years. Once transferred to the forest floor, this woody material contributes to decomposition, heterotrophic respiration, and soil carbon formation, linking branch turnover directly to broader ecosystem carbon dynamics (Marvin and Asner, 2016).

In comparison with previous measures, the branch turnover rates estimated here are broadly aligned with those derived from destructive approaches, particularly those shown in the pioneering work of Lim et al. (2024). However, important ecological and methodological differences exist between the two studies. Lim et al. (2024) and colleagues primarily examined pine stands using a crown-ascent approach, whereas this study quantified turnover directly within structurally complex temperate broadleaf trees. Broadleaf species exhibit greater architectural irregularity, crown plasticity and self-shading than many conifers (Loyd et al., 2024), potentially leading to different branch turnover dynamics. The species-specific differences observed here were small and uncertain and may partly reflect size differences between species. The mean tree-level branch turnover estimates reported here (8.44% yr*^−^*^1^) remain difficult to compare to the destructive estimates of Lim et al. (14% yr*^−^*^1^). The relatively high variance associated with both studies highlights the need for additional destructive validation, particularly within temperate broadleaf forests where branch dynamics remain poorly understood.

The clearest ecological pattern identified in this study was the strong decline in branch turnover rate with increasing tree size (DBH). Smaller trees consistently exhibited higher turnover rates than larger individuals, which aligns with the higher aboveground wood production found in smaller trees by Piponiot et al. (2022). This relationship is consistent with expected ontogenic shifts in crown structure and light competition (Adams et al., 2007; Machado Nunes Romeiro et al., 2022). Sub-canopy trees must continually optimise crown architecture while competing for limiting light availability (Harris and Bassuk, 1993), potentially making the replacement of shaded or inefficient branches more favourable than long-term maintenance. In contrast, canopy-dominant trees experience reduced competitive pressure for light and may therefore retain branches for longer periods, leading to lower rates of branch turnover (Adams et al., 2007). Branch turnover in larger trees may consequently be driven more by gradual crown restructuring and stochastic disturbance than by rapid developmental self-pruning. However, as branch turnover rate is defined relative to standing branch biomass, the lower relative rates observed in larger trees does not necessarily imply lower absolute biomass losses, which may still be substantial following stochastic disturbance.

Species composition may also influence branch turnover through differences in biotic interactions, architecture, growth strategy, and disturbance susceptibility (Corney et al., 2006). The elevated representation of Ash (*Fraxinus excelsior*) within the wider 18 ha plot is particularly noteworthy given the progression of Ash dieback disease (*Hymenoscyphus fraxineus*) across UK woodlands during the study period (Kirby, n.d.). Ash dieback is associated with crown deterioration, branch mortality, and canopy thinning, all of which may accelerate branch turnover independently of normal developmental self-pruning processes. The disease has additionally been shown to alter competitive dynamics within woodlands by increasing canopy openness and facilitating the expansion of species such as Hazel (*Corylus avellana*) and Sycamore (*Acer pseudoplatanus*)(Schei et al., 2024; Needham et al., 2016). The higher mean tree-level branch turnover rate of Hazel (10.3% yr*^−^*^1^) observed in this study may therefore partially reflect increased canopy space resulting from localised ash decline, allowing for more rapid architectural restructuring and crown expansion. However, contrary to initial expectations, spatial location effects were relatively weak despite the anticipation that areas with greater ash abundance would exhibit elevated turnover rates due to canopy opening associated with ash dieback. This may partly reflect the relatively even distribution of Ash individuals within the 1.4 ha plot, potentially limiting its influence on broader subplot-level turnover patterns. Incorporating neighbourhood-scale measures of Ash density surrounding individual trees may therefore provide a more sensitive approach for detecting disturbance-driven turnover responses in future studies. Interestingly, Ash exhibited the greatest proportional replacement of branch biomass among the species examined (Table 1 - gain:loss ratio = 1.30), potentially reflecting the combined influence of rapid crown restructuring and disturbance-driven branch loss. Taller trees tend to be less affected than smaller trees in relation to adult crown defoliation (Erfmeier et al., 2019), potentially suggesting a life-history strategy shift towards rapid growth in surviving Ash individuals. Although species-level effects remained uncertain, these patterns collectively suggest that disturbance processes and species-specific life-history traits may meaningfully influence woody branch carbon turnover dynamics.

The higher predicted mean branch turnover rate for the 18 ha plot relative to the examined 1.4 ha subplot was likely primarily driven by the greater abundance of small individuals within the larger population (Fig. S1). At the ecosystem scale, these model predictions suggests that woody carbon cycling within temperate forests may occur more rapidly than is typically assumed in forest carbon models (Muller-Landau et al., 2021). Temperate forests are generally considered to exhibit intermediate carbon turnover rates between boreal and tropical systems (Wang et al., 2018), raising the possibility that branch turnover may represent a larger flux within highly productive tropical forests. Given that tropical and boreal forests store substantially greater carbon densities than temperate forests (Pan et al., 2011), underestimation of branch turnover within these systems could have important implications for global estimates of woody carbon residence time and forest carbon cycling (Muller-Landau et al., 2021).

Repeated TLS scans have increasingly enabled non-destructive quantification of forest structural dynamics across multiple spatial scales, including tree growth, crown architecture, and aboveground biomass allocation (Raumonen et al., 2013; Hackenberg et al., 2015; Calders, Newnham, et al., 2015). However, resolving branch-level correspondence through time has previously remained challenging due to the combined effects of point cloud alignment uncertainty, natural structural growth, and stochastic variation in QSM reconstruction (Sorokina et al., 2026). In particular, broadleaf trees with co-dominant stems and complex crown architectures introduce substantial topological ambiguity between time points. Small differences in trunk or early-order branch assignment can propagate through the branch hierarchy, altering subsequent branch identities and reducing comparability between QSMs (Sorokina et al., 2026). Consequently, successful branch matching required balancing restrictive candidate selection with sufficient flexibility to accommodate growth, branch sag, and reconstruction uncertainty. Despite these challenges, the framework successfully generated a bi-temporal dataset of branch-level structural dynamics for Wytham Woods, demonstrating the potential of TLS-derived QSMs for resolving previously unquantified woody turnover processes.

Several sources of uncertainty nevertheless remain in the predictions and measures produced in this study. Measures of BTR depend on the matching. QSM reconstruction noise, limited branch orders, partial breakage of branches and differing trunks between scans may have strong impacts on the overall estimates. Additionally, uneven species representation within the subplot dataset may have influenced species-level turnover estimates, particularly where species also differed strongly in size structure. For example, Oak (*Quercus robur*) individuals were generally larger (mean DBH = 63.1 cm), whereas Hazel individuals were substantially smaller (mean DBH = 9.13 cm), potentially confounding species effects with ontogenetic size-related turnover patterns. However, the broader negative relationship between DBH and branch turnover remained consistent when predictions were scaled to the full 18 ha inventory. An additional limitation is the lack of destructive validation data for temperate broadleaf trees. Although the turnover estimates presented here are comparable to those reported by Lim et al. (2024), their measurements were derived primarily from pine stands, which differ substantially in crown architecture and branching dynamics from broadleaf systems (Muukkonen and Lehtonen, 2004). Future improvements in QSM reconstruction consistency, combined with destructive validation datasets and potentially machine-learning-assisted branch correspondence methods, may further improve the accuracy and ecological interpretability of branch turnover estimates.

These findings could have important implications for forest carbon modelling and ecosystem carbon accounting. Using our branch matching algorithm, branch turnover measured from bi-temporal TLS data represents a substantial and previously under-resolved woody carbon flux, suggesting that the residence time of woody branch biomass may be shorter than commonly assumed. Failure to account for this internal recycling pathway could lead to underestimation of woody productivity and misrepresentation of carbon transfer between living biomass, deadwood, and soil pools (Montané et al., 2017; Lim et al., 2024). Beyond carbon accounting, this study demonstrates the potential of repeated TLS observations for quantifying fine-scale structural dynamics within forests. As remote sensing technologies continue to develop, branch-level turnover estimates may become increasingly important for understanding forest responses to disturbance, improving ecosystem models, and informing forest management strategies designed to balance timber production, biodiversity, and carbon sequestration (Lechner et al., 2020).

## Conclusion

We developed an automated workflow that matches branches between independently reconstructed QSMs of the same tree, allowing branch loss and gain within individual crowns to be separated using repeated TLS. Trunk standardisation, global one-to-one assignment and anchor-based refinement together allowed first- to third-order branches to be tracked across 687 broadleaf trees with complex, often co-dominant architectures with 81% of manually checked branches classified correctly in a preliminary assessment.

Applied to Wytham Woods, the workflow gave a mean tree-level branch turnover rate of 8.44% yr*^−^*^1^ between 2016 and 2022 (about 5% yr*^−^*^1^ of standing branch biomass at the plot level), which declined strongly with tree size. If confirmed, rates of this magnitude would make branch turnover a meaningful flux in temperate woodland carbon budgets. Confirming them requires larger, independent validation, more consistent QSM reconstruction, and application to other sites and longer time series. The current workflow demonstrated here provides a basis for that future work. As forest carbon accounting becomes increasingly important in climate mitigation and ecosystem management (Muller-Landau et al., 2021), improved representation of branch turnover may help refine understanding of carbon residence times, woody productivity, and the long-term stability of forest carbon sinks.

## Supporting information

SOM

## Author contributions

JD co-conceived the ideas and co-designed the methodological approach with SMKM, with input from RSG. SC and KC collected and cleaned the pertinent data and JD accessed it via an open-access repository. YM provided access to complementary study site data. JD wrote the code, performed the analyses and wrote the manuscript. All authors contributed to subsequent versions of the manuscript and gave final approval for preprint.

## Data availability

TLS and QSM data from: https://doi.org/10.5281/zenodo.7307955. Reconstructed 2022 QSMs are large files and will be made available from the corresponding author on request.

## Code and data for peer review

The branch matching code along with analyses can be found at: https://github.com/jehdawson24/QSM_branch_matching_V1.0.0

