## Supplementary material for "Quantifying Tree-Level Branch Turnover Rates Using Terrestrial LiDAR": SOM

### Supporting Information

#### Acronyms

- Basal Area = BA
- Barro Colorado Island = BCI
- Branch Turnover Rate = BTR
- Diameter at Breast Height = DBH
- Light Detection and Ranging = LiDAR
- Quantitative Structural Model(s) = QSM(s)
- Terrestrial Laser Scanning = TLS

#### Species codes

- *Acer pseudoplatanus* = ACERPS
- *Corylus avellana* = CORYAV
- *Crataegus monogyna* = CRATMO
- *Fraxinus excelsior* = FRAXEX
- *Quercus robur* = QUERRO

#### Appendix tables and figures

| Scale | Metric | Measurement | | | | | Totals | Unit |
|---|---|---|---|---|---|---|---|---|
| **Plot** | Species | ACERPS | QUERRO | FRAXEX | CORYAV | CRATMO | | |
| | No. trees | 512 | 34 | 75 | 43 | 23 | 687 | |
| | T1 Carbon | 158 | 56.8 | 35.2 | 1.48 | 0.997 | 252 | Mg C |
| | T2 Carbon | 156 | 56.4 | 39.4 | 1.55 | 0.930 | 254 | |
| | Carbon Change | -2.00 | -0.383 | 4.28 | 0.0688 | -0.0671 | 1.90 | |
| **Branch** | T1 Carbon | 88.7 | 30.7 | 19.8 | 1.17 | 0.730 | 141 | Mg C |
| | T2 Carbon | 85.1 | 30.9 | 21.7 | 1.24 | 0.684 | 140 | |
| | Carbon Change | -3.54 | 0.197 | 1.87 | 0.0635 | -0.0455 | -1.46 | |
| | Carbon loss | 27.4 | 7.27 | 6.21 | 0.694 | 0.494 | 42.1 | |
| | Carbon loss (annual) | 4.57 | 1.21 | 1.04 | 0.116 | 0.0823 | 7.01 | Mg C $yr^{-1}$ |
| | Net carbon change (annual, per ha) | -0.422 | 0.0234 | 0.222 | 0.00756 | -0.00541 | -0.174 | Mg C $ha^{-1}yr^{-1}$ |
| | Carbon loss (annual, per ha) | 3.26 | 0.865 | 0.739 | 0.0826 | 0.0588 | 5.01 | |
| | Carbon gain (annual, per ha) | 2.84 | 0.888 | 0.962 | 0.0901 | 0.0534 | 4.84 | |

**Table S 1:** Plot- and branch-level carbon dynamics for the dominant tree species within the 1.4 ha Wytham Woods subplot. Values are reported for *Acer pseudoplatanus* (ACERPS), *Quercus robur* (QUERRO), *Fraxinus excelsior* (FRAXEX), *Corylus avellana* (CORYAV), and *Crataegus monogyna* (CRATMO), together with totals across all species. The table summarizes species abundance (number of trees), 2016 (T1) and 2022 (T2) carbon stocks, absolute changes between sampling periods, total and annual branch carbon loss, and estimated annualized branch carbon gains, losses, and net changes. Stocks and absolute changes are expressed in megagrams of carbon (Mg C), annual branch loss in Mg C $yr^{-1}$, and area- and time-standardized rates in Mg C $ha^{-1}$ $yr^{-1}$.

| **Model** | **Population-level effects** | **Group-level effects** |
|:---:|---|---|
| M1 | DBH | Species |
| M2 | DBH, basal area, stem density | Species |
| M3 | DBH | Species + location |
| M4 | DBH, basal area, stem density | Species + location |
| M5 | DBH | Species-specific DBH slope + location |

**Table S 2:** Candidate hierarchical Bayesian beta regression models used to assess the drivers of branch turnover rate (BTR).

| **Parameter** | **Value** |
| --- | --- |
| Trunk divergence | Angle $> 25^\circ$, or centre separation $> 0.5$ m above the lowest first-order branch. |
| Fork fallback | $> 60^\circ$, confirmed by $> 45^\circ$ at the next step. |
| Search window | $\pm 7.5\%$ of tree height. |
| Weights | Base position: 3.0; fractional attachment: $1.5\times$ order scale (0.2 / 0.7 / 1.0 for orders 1 / 2 / $\geq 3$); azimuth: 1.2; morphology: 1.0; spatial containment: 0.8 (bounding box padded by 20%); height rank: 0.6; length: 0.1; parent base: 0; anchor: 2.5. |
| Volume-loss penalty | Applied when the T2 branch retains $< 20\%$ of the T1 volume. |
| Acceptance | Confidence $\geq 0.7$; cost $\leq 3.25$ ($\leq 2.25$ for T1 branches $< 10$ L). |
| Anchors | Confidence $\geq 0.9$; 5 nearest anchors; sibling anchors in Phase 3. |
| Reported orders | 1–3. |

**Table S 3:** Parameters and decision thresholds used for branch matching between the 2016 (T1) and 2022 (T2) terrestrial laser scanning surveys. The table summarises the geometric criteria used to identify trunk divergence and branch forks, the search window relative to tree height, and the weighting factors applied during branch matching. Additional parameters include the volume-loss penalty, confidence and cost thresholds for match acceptance, anchor selection criteria, and the branch orders included in the reported results.

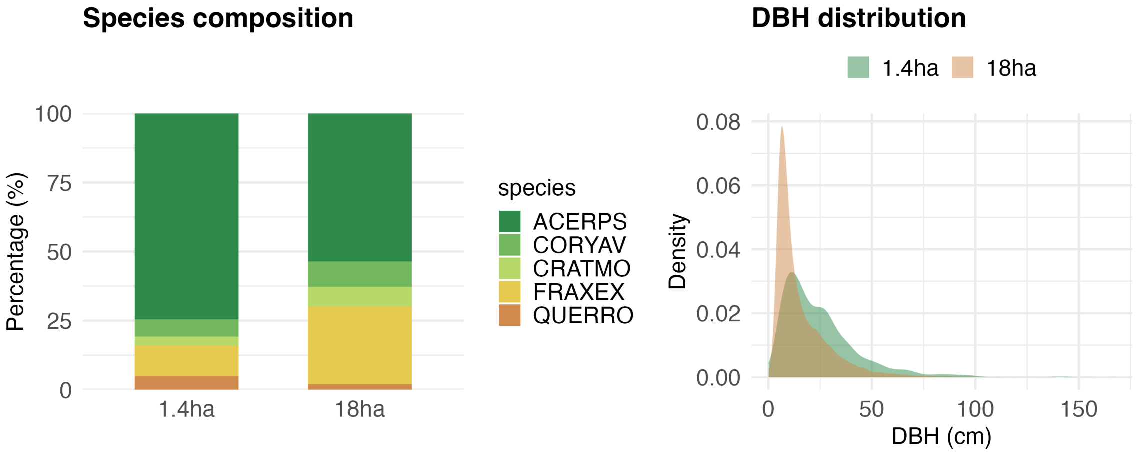


**Figure S 1:** Comparison of species composition and DBH distributions between the 1.4 ha and 18 ha study plots. The left panel shows the relative species composition of each plot as stacked bar charts, where colours represent individual species and segment size indicates the percentage contribution of each species to the total number of individuals recorded. The right panel shows the diameter at breast height (DBH) distributions for each plot as overlaid density curves, with the green curve representing the 1.4 ha plot and the brown curve representing the 18 ha plot.

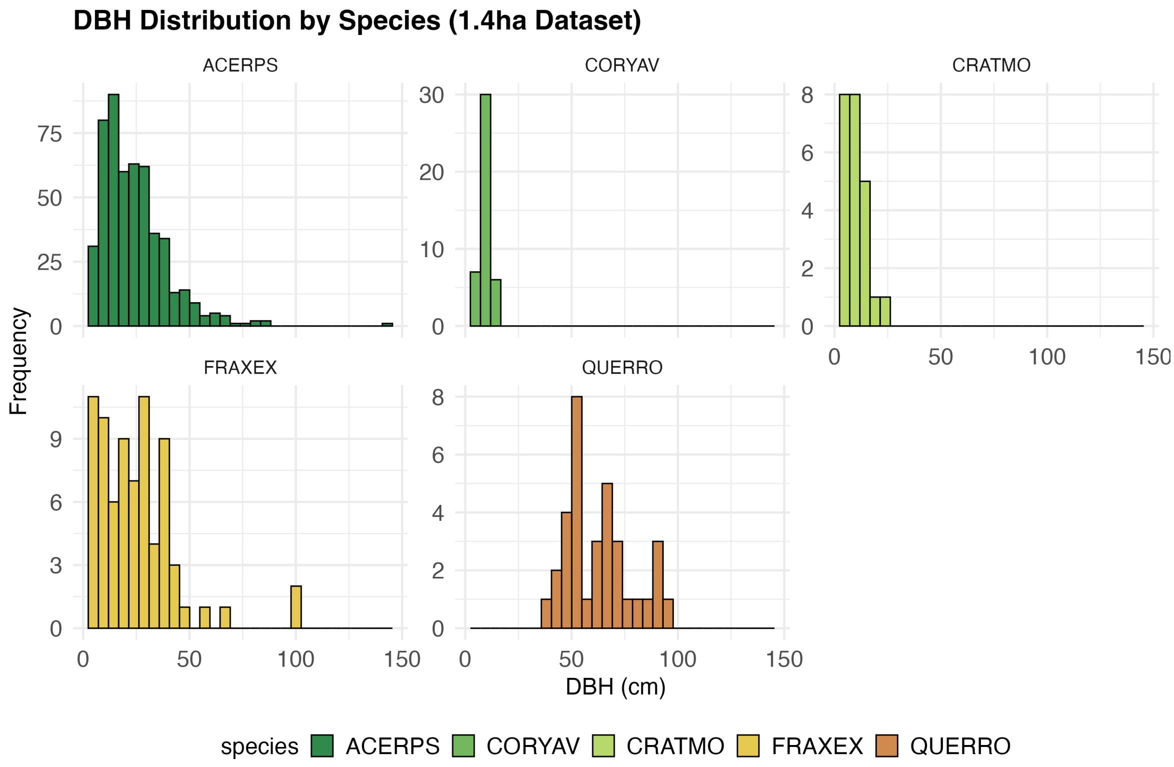


**Figure S 2:** Diameter at breast height (DBH) distributions for each study species within the 1.4 ha dataset. Histograms show the frequency distribution of DBH values for individual species, with each panel representing a different species identified by the species code in the panel title. Bar colours correspond to species identity as indicated in the legend.

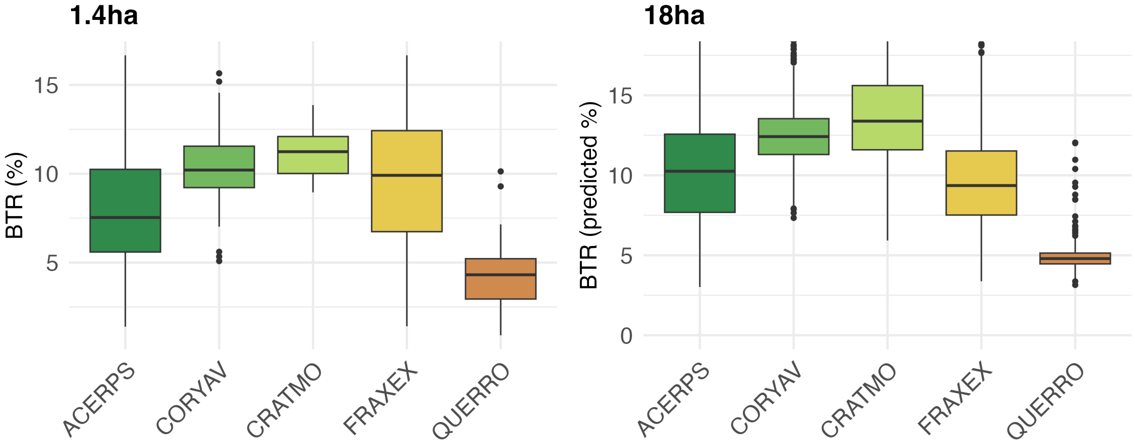


**Figure S 3:** Distribution of branch turnover rates (BTR) for each species in the 1.4 ha and 18 ha study plots. The left panel shows observed BTR distributions for species within the 1.4 ha plot, while the right panel shows predicted BTR distributions for species within the 18 ha plot. Boxplots display the median, interquartile range, and range of values, with points representing outliers.

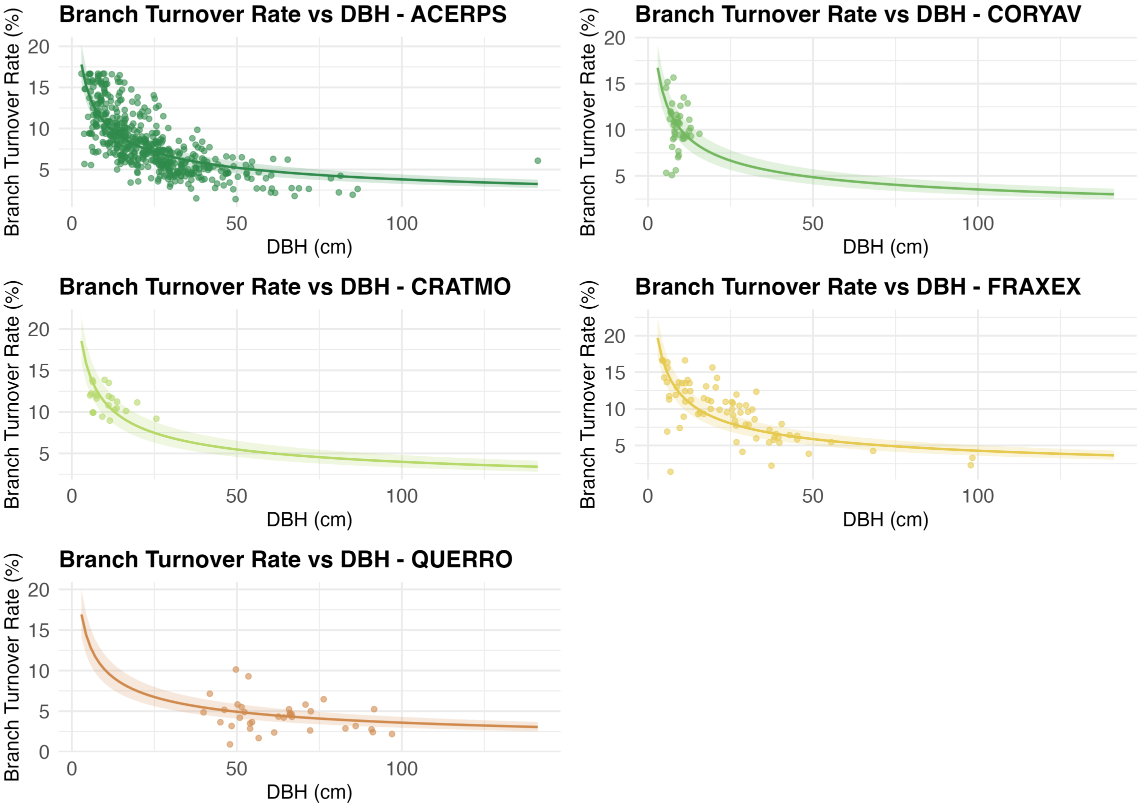


**Figure S 4:** Relationship between branch turnover rate (BTR) and diameter at breast height (DBH) for each study species. Each panel represents an individual species, identified by the species code in the panel title. This is for the following species *Acer pseudoplatanus* (ACERPS), *Quercus robur* (QUERRO), *Fraxinus excelsior* (FRAXEX), *Corylus avellana* (CORYAV), and *Crataegus monogyna* (CRATMO). Points represent individual trees and their observed branch turnover rates, while the fitted curves show the predicted relationship between DBH and branch turnover rate for each species. Shaded regions around the curves indicate confidence intervals for the model predictions.

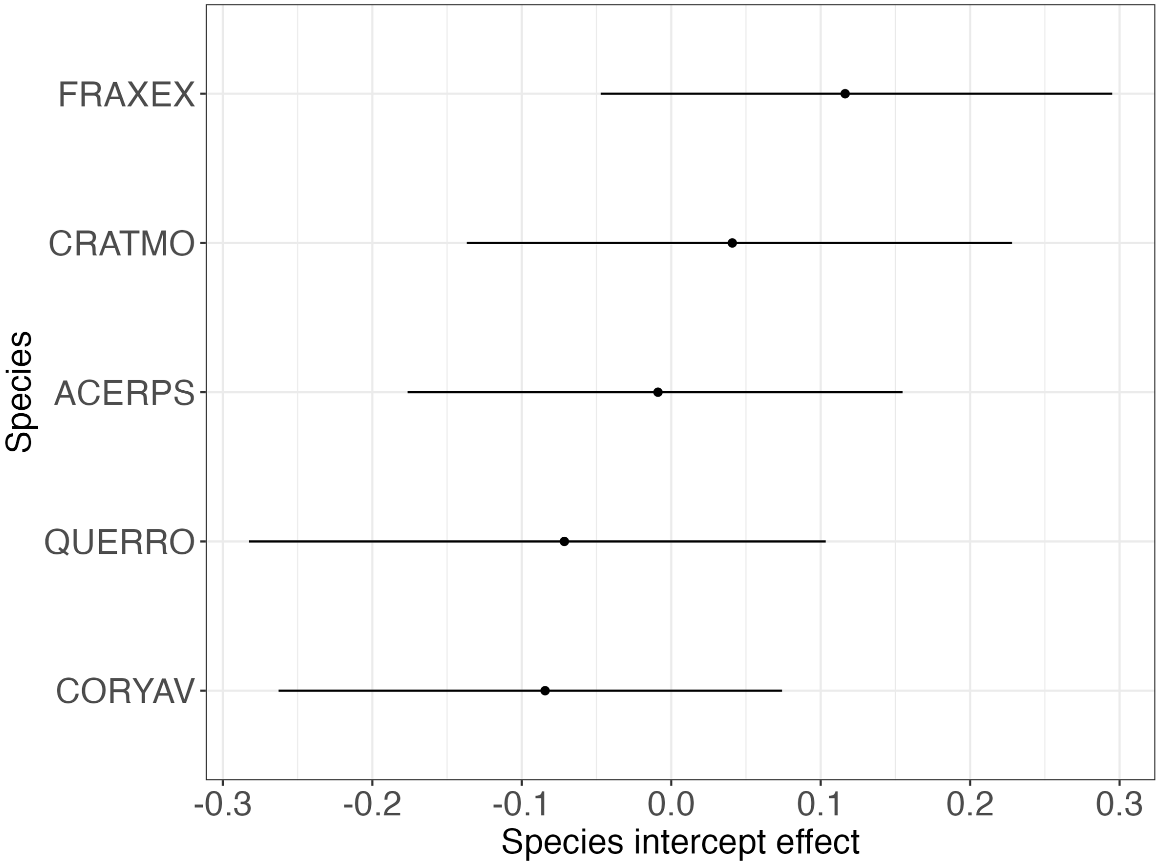


**Figure S 5:** Species-specific intercept effects estimated from the selected model (M3). Points represent the posterior mean intercept estimates for each species, while horizontal lines indicate the 95% credible intervals. All species-specific credible intervals overlap zero, indicating no strong evidence for species-level differences in intercept effects within the model.

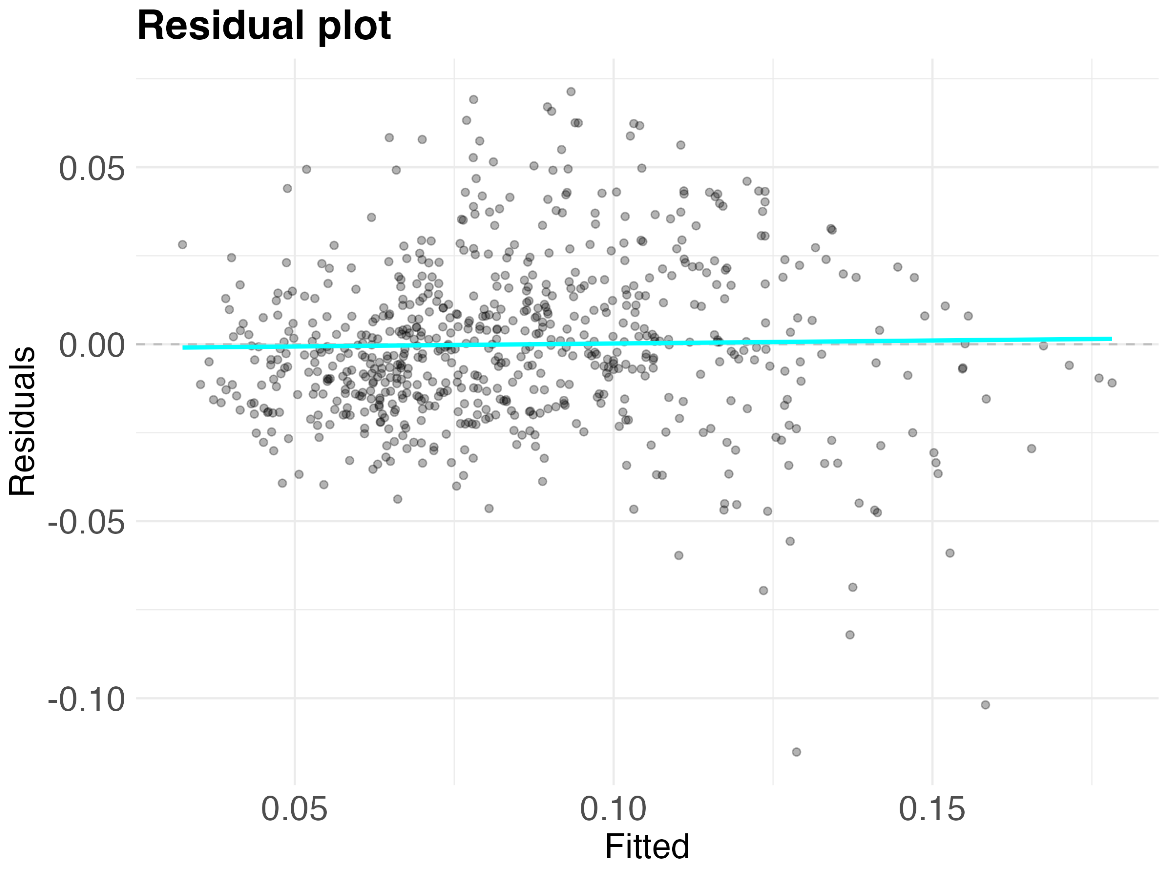


**Figure S 6:** Residual plot showing the relationship between fitted values and model residuals. Points represent individual observations, with the grey dashed horizontal reference line indicating zero residual error. Residuals are evenly distributed around zero across the range of fitted values, which is indicated by the light blue line, suggesting no strong systematic bias and indicating an adequate overall model fit.
